# Keratinocyte PIEZO1 contributes to diabetic mechanical hypersensitivity

**DOI:** 10.64898/2026.11.30.770291

**Authors:** Dianise M. Rodríguez García, Jonathan D. Enders, Alexander Fike, Julia Kasprzak, Cheryl L. Stucky

**Affiliations:** Department of Cell Biology, Anatomy and Neurobiology, Medical College of Wisconsin, Milwaukee, WI, USA; Blood and Tissue, Versiti Blood Health, Milwaukee, WI, USA; Department of Dermatology, Medical College of Wisconsin, WI, USA

**Author notes:** **Conflict of Interest:** Authors have no conflict of interest to report.

## Abstract

Diabetes causes debilitating complications, including diabetic peripheral neuropathy (DPN) and impaired wound healing, for which effective treatments remain limited. Although most studies of diabetic sensory dysfunction have focused on sensory neurons, emerging evidence indicates that epidermal keratinocytes actively modulate cutaneous sensation and may contribute to chronic pain. Here, we investigated whether keratinocyte PIEZO1 contributes to aberrant mechanical sensation and poor wound healing in diabetes. Using a conditional epidermal PIEZO1 knockout mouse and evoked and non-evoked behavioral assays, we found that keratinocyte PIEZO1 deletion reduced mechanically evoked hypersensitivity in streptozotocin-induced diabetic mice without altering non-evoked pain-like behaviors. Keratinocytes isolated from mouse models of both type 1 and type 2 diabetes also showed an increased proportion of cells responsive to the PIEZO1 agonist Yoda1 despite no increase in epidermal *Piezo1* mRNA. In contrast, epidermal PIEZO1 deletion did not improve impaired wound healing in diabetic mice, suggesting that PIEZO1 differentially contributes to these two diabetes-associated complications. Together, these findings identify keratinocyte PIEZO1 as a contributor to mechanically evoked hypersensitivity in diabetic mice and establish keratinocytes as active participants in diabetic sensory dysfunction.

## 2. Introduction

Diabetes is a major global health burden, affecting over 400 million people worldwide [25,43,46]. Diabetic peripheral neuropathy (DPN) is a debilitating complication of diabetes, affecting nearly half of people living with diabetes and leading to a complex sensory phenotype[1,14]. Patients with DPN experience burning or shooting pain and hypersensitivity to touch, often alongside progressive loss of sensation. Impaired wound healing is another devastating complication of diabetes. Combined with progressive sensory loss in DPN, diabetic wound healing deficits increase the risk of chronic diabetic foot ulcers, infection, and lower limb amputation[3,27]. Despite their substantial impact on quality of life, effective treatments remain limited for both DPN and impaired wound healing. Lifestyle changes may slow disease progression but do not reverse or directly target diabetes complications[10,13,19,33], while current pharmacological approaches (*e.g.*, antidepressants or gabapentinoids) provide incomplete relief for many patients and can cause undesirable side effects. Meanwhile, no clinically approved therapies currently reverse the loss of sensation associated with DPN or substantially improve wound-healing deficits and ulceration in diabetes. Thus, identifying common cellular and molecular mechanisms that drive sensory dysfunction and wound-healing deficits in diabetes will open the door to developing more effective treatments for these complications and improving patient quality of life.

Epidermal keratinocytes modulate sensation and are crucial for wound healing[5,30,32,40,44]. Ongoing hyperglycemia and inflammation associated with diabetes diminish keratinocyte wound healing capacity [21,35,45] and may alter keratinocyte sensory function, contributing to diabetic sensory complications. Mechanotransduction may be a potential convergent mechanism linking wound repair and sensory complications [47,53]. Keratinocytes highly express the mechanosensitive ion channel PIEZO1 [11,29]. Although keratinocyte PIEZO1 modulates mechanical sensation and wound healing[18,28,29], it is currently unknown whether PIEZO1 in keratinocytes also modulates mechanical hypersensitivity and impaired wound healing in systemic metabolic disorders such as diabetes.

Here, we tested the hypothesis that keratinocyte PIEZO1 function contributes to diabetes-associated mechanical hypersensitivity. Using streptozotocin (STZ)-induced type 1 diabetes (T1D) in mice with conditional deletion of epidermal PIEZO1, we examined the contribution of keratinocyte PIEZO1 to evoked and non-evoked sensory behaviors. We also assessed keratinocyte responses to PIEZO1 activation and confirmed these findings in the leptin-receptor deficient model of type 2 diabetes (T2D), as well as in human donor tissues from individuals with diabetes and non-diabetic controls. Together, our findings demonstrate that keratinocyte PIEZO1 contributes to diabetic mechanical hypersensitivity and that this mechanism is relevant in rodent models of both T1D and T2D.

## 3. Methods

### 3.1 Animals

All animal procedures were conducted in strict accordance with the NIH Guide for the Care and Use of Laboratory Animals and in accordance with the Institutional Animal Care and Use Committee at the Medical College of Wisconsin (Milwaukee, WI; approval #0383). 8- to 10-week-old female and male mice were used for these studies. All animals were bred in-house and maintained in climate-controlled rooms on a 12:12 light/dark cycle. Mice were given free access to food and water, except during fasting required for streptozotocin-induced diabetes. For all experiments, male and female mice were used and analyzed separately. Whenever sex differences were noted, data are shown split by sex. Otherwise, data for male and female mice are combined.

#### 3.1.1. Streptozotocin-induced diabetes

Type 1 diabetes (T1D) was induced via intraperitoneal injection of streptozotocin (STZ; Sigma, Cas No. 18883-66-4). 8-10-week-old male and female mice were fasted for 3 hours before receiving an intraperitoneal injection of control sodium citrate buffer (pH 4.5) or STZ dissolved in sodium citrate buffer (pH 4.5). Diabetic status was confirmed 72 hours after the initial injection by measuring fasting blood glucose (FBG), where FBG ≥ 250 mg/dL is considered diabetic. We used the Ascensia Contour Next Gen Blood Glucose Monitor and glucose strips to measure fasting blood glucose. Mice that did not meet the threshold for diabetes were given an additional intraperitoneal injection of 30 mg/kg STZ every three days until they became diabetic or received a maximum cumulative dose of 240 mg/kg STZ. Mice that received the maximum cumulative STZ dose and did not meet the diabetic criteria were excluded from the study.

#### 3.1.2 Mouse model for Keratin-14 conditional deletion of PIEZO1

A Keratin14 Cre (*Krt14*^Cre^) driver was used to target epidermal keratinocytes, as keratin14 (*Krt14,* K14) is widely expressed in keratinocytes as early as E9.5[8]. *Krt14*^Cre^ mice (Jackson Laboratory) were crossed with *Piezo1*^loxp/loxp^ mice (Jackson Laboratory) to obtain offspring with PIEZO1 knockout in K14-expressing cells (*Krt14*^Cre+^ *Piezo1*^loxp/loxp^; PZ1cKO) or littermate controls (*Krt14*^Cre-^ *Piezo1*^loxp/loxp^; Wt).

#### 3.1.3. db/db mice

6-7-week-old B6.BKS(D)-*Lepr^db^*/J (Strain # 000697, referred to as *db/db* throughout the manuscript) male and female mice were purchased from The Jackson Laboratory. At 8-10 weeks of age, mice were euthanized, and hind paw skin was collected for keratinocyte isolation and culture.

#### 3.1.4 Mouse model for Keratin-14 conditional mT/mG mice

*Krt14*^Cre^ mice (Jackson Laboratory) were mated with *GT(ROSA)26Sor^tm4(ACTB-tdTomato,^*^-EGFP_Luo^/J mice (mTmG, Jackson Laboratory) to obtain offspring that express cell membrane-localized EGFP in K14-expressing cells (*Krt14*^Cre+^ *GT(ROSA)26Sor^tm4(ACTB-tdTomato,^*^-EGFP_Luo^/J; K14c-mT/mG) or littermate controls (*Krt14*^Cre-^ *GT(ROSA)26Sor^tm4(ACTB-tdTomato,^*^-EGFP_Luo^/J; Ctrl-mT/mG).

### 3.2 Behavioral assessment

#### 3.2.1 Assessment of mechanical sensitivity

Mice were habituated to the test chamber (1.5 hours) and the experimenter (30 minutes) for all behavioral testing. A variety of tests were performed to assess mechanical sensitivity by an experimenter who was blinded to genotype and treatment. von Frey filament testing was performed using the up-down method (0.2-13.73 mN filaments) to determine mechanical withdrawal threshold[9]. The paintbrush assay assessed mechanical sensitivity to light, dynamic stimuli. The hind paw was stimulated 10 times by sweeping a thin horsehair paintbrush across the plantar skin (from the heel to the toe pads), maintaining consistent speed and force across applications. Response frequency was recorded and characterized as null (no withdrawal), normal (simple, up-down withdrawal), or aversive (withdrawal accompanied by biting, flicking, or additional paw-tending behaviors). 3) Response to noxious needle was assessed by stimulating the hind paw with a needle 10 times. As in brush testing, response frequency and characteristics were recorded as previously described[28,29,37,39].

#### 3.2.2 Mouse Grimace Scale using PainFace

Mice were acclimated to 3-D-printed behavior boxes with an open front (5” x 3” x 3”) for 1 hour the day before video recording. On the experimental day, mice were acclimated to the room for 1 hour, placed in the chamber, and allowed to acclimate for 30 minutes before 30 minutes videos were recorded with a tripod-mounted Sony CX405 video camera. Recordings were exported, labeled, and uploaded to painface.net for analysis at a medium sampling rate (10 frames per second). The mean MGS score from all 4+FAU frames, calculated using PainFace software, was plotted for each animal [3].

#### 3.2.3 Postural assessment using BlackBox

Mice were acclimated to the BlackBox Bio[52] chamber for 30 minutes the day prior to experimental recordings. On the experimental day, mouse cages were acclimated to the room for 1 hour prior to recordings. Mice were placed into test chambers, and the experimenter began 30 minutes of recording before leaving the room.

### 3.3 Keratinocyte isolation

Keratinocytes were isolated as previously described[28–30,40]. Mice were deeply anesthetized using isoflurane and euthanized by cervical dislocation. Glabrous skin of both mouse hind paws was dissected and incubated in 20mg/mL dispase for 45 minutes at room temperature. The epidermis was separated from the dermis and incubated in 50% EDTA and 0.05% trypsin in Hank’s Balanced Salt Solution (HBSS) without calcium chloride, magnesium chloride, or magnesium sulfate for 27 minutes at room temperature. After the addition of 15% heat-inactivated fetal bovine serum, epidermal sheets were mechanically dissociated by rubbing against the base of the petri dish. The solution was centrifuged, and the pellet was resuspended in EpiLife media with 1% human keratinocyte growth supplement, amphotericin B (250 mg/mL amphotericin B and 205 mg/mL sodium deoxycholate), and 0.25% penicillin-streptomycin. Cells were plated on coverslips coated with collagen I (A1048301) for calcium imaging studies. Cells were fed 1-2 hours after plating and incubated at 37°C and 5% CO_2_. Cell culture medium was replaced 48 hours after plating.

### 3.4 Human keratinocyte isolation

Immediately following collection, skin samples were immersed in EpiLife medium supplemented with 1% human keratinocyte growth supplement, amphotericin B, 0.25% penicillin-streptomycin, and 10 mg/mL dispase, and stored at 4°C overnight. After isolating the epidermis from dermal tissue, the human epidermis samples were processed as outlined above.

#### 3.4.1 Discarded surgical tissue from human donors

All human donor skin acquisitions were performed in accordance with national and local guidelines (IRB: PRO00046857). All data were de-identified to protect patient information. Froedtert Tissue Bank staff or the JK team obtained consent from patients undergoing various surgical interventions before collecting discarded skin tissue. The Froedtert Tissue Bank provided samples from healthy control donors. The JK team provided samples from skin donors with Type 2 diabetes.

#### 3.4.2 *Post*-mortem ankle skin tissue

Ankle skin from deceased organ donors was obtained through our collaboration with the Versiti Organ and Tissue Recovery team. The Versiti team provided two to three 6-mm-diameter ankle skin punches from each leg.

### 3.5 Calcium imaging

Calcium imaging experiments were performed on mouse and human keratinocytes 3 days after plating on glass coverslips. Cells were incubated with the ratiometric calcium indicator dye Fura 2-AM (2.5 µg/mL) in 2% bovine serum albumin for 45 minutes, then in extracellular normal HEPES buffer (ENH; pH 7.4, ±0.03; 320, ±3 mOsm; in mM: 150 NaCl, 10 HEPES, 8 glucose, 5.6 KCl, 2 CaCl2, 1 MgCl2) before imaging. Coverslips were mounted on a Nikon Eclipse Ti2 inverted microscope and perfused with room-temperature ENH. Fluorescence images were obtained at 340 and 380 nm using Nikon Elements software (Nikon Instruments, Melville, NY). Following a 1-minute baseline incubation in ENH, keratinocytes were exposed to 125nM Yoda1 for 3 minutes, ENH for 3 minutes, 1 µM Yoda1 for 3 minutes, and ENH for 2 minutes. All solutions were perfused at a rate of 6 mL/min. Keratinocytes were included in the response-magnitude analysis if they showed a ≥30% increase from baseline after Yoda1 application at either concentration.

### 3.6 qPCR from mouse epidermis

Glabrous hind paw skin was isolated from STZ-injected mice, *Db/Db* mice and their respective controls. Epidermis was separated (as in the culture section), stored in TRIzol at -80 °C and later homogenized using a Bead Mill. RNA was isolated using Direct-zol^TM^ RNA Miniprep Plus (Zymo Research). Total RNA content was assessed using a Nanodrop Light Spectrophotometer (Termi Scientific). cDNA was generated using the SuperScript™ IV First-Strand Synthesis System. (Invitrogen). Quantitative real-time PCR reaction was performed using a Bio-Rad CFX96 Touch Real-Time PCR Detection System. All samples were run in technical triplicates, and gene expression was normalized to GAPDH. The following primer sequences were used for experiments using mouse samples: mPiezo1-qF: CTTACACGGTTGCTGGTTGG; mPiezo1-qR: CACTTGATGAGGGCGGAAT; mGAPDH-qF: CCTCGTCCCGTAGACAAAATG; mGAPDH-qR: TGAGGTCAATGAAGGGGTCGT.

### 3.7 Wound healing assays and proliferation assessment

#### 3.7.1 *In vitro* wound healing assay

Vehicle and STZ-injected mice were euthanized 6-7 weeks following induction, and keratinocytes were isolated and cultured as described above. Primary mouse keratinocytes were plated in a 24-well plate, the medium was changed 48 hours post-plating, and studies began at 72 hours post-plating (90-100% confluency). Using a sterile 20 µL pipette tip, the middle section of each well was scraped to create a wound. Each well was thoroughly rinsed with HBSS before adding either vehicle- or Yoda1-containing culture media. Two hours following the addition of vehicle or Yoda1 solution, this solution was removed, the plate was washed with HBSS, and normal media was added back to each well. Pictures of each region of interest were taken at baseline and every 4 hours up to 24 hours.

#### 3.7.2 *In vivo* wound healing assay

Control and PZ1cKO mice were used 6-7 weeks following vehicle or STZ injection. Mice were deeply anesthetized (2% isoflurane), and a single 4mm skin punch was made in the back of the mouse. After recovery, mice were individually housed to prevent cage mates from aggravating the wound. Pictures of the wound were taken every other day until the wound healed, up to 2 weeks post-wound induction. Each picture included a ruler for scale.

### 3.8 Immunoblotting

K14c-mT/mG and Ctrl-mT/mG mice were deeply anesthetized and transcardially perfused with ice-cold phosphate-buffered saline prior to euthanasia and tissue harvest. Hind paw skin, lumbar dorsal root ganglia, kidney, and lung were dissected, flash-frozen, and homogenized in RIPA buffer with protease inhibitors (Halt Protease Inhibitor Cocktail, EDTA-Free; ThermoFisher). Samples were denatured at 95°C for 5 minutes in Laemmli buffer and β-mercaptoethanol, and 15 μg protein were loaded per well in a 4-15% Mini-PROTEAN TGX gel, separated by electrophoresis, and transferred to a methanol-activated, fluorescence-compatible PVDF membrane. Membranes were blocked for 1 hour at room temperature in SuperBlock (ThermoFisher) and incubated in primary antibody at 4°C overnight (1:1 Tris-buffered saline Tween 0.1% (TBST): SuperBlock; rabbit anti-GFP, 1:1000, ThermoFisher #A-11122; mouse anti-β-actin, 1:1000, Millipore, MAB1501). Blots were washed three times in TBST, incubated in secondary antibody (1:1 TBST: SuperBlock; LI-COR anti-rabbit IRDye 680RD 1:10000; LI-COR anti-mouse IRDye800CW 1:10000) at room temperature for 1 hour, washed three times in TBST, placed in TBS, and imaged on an LI-COR Odyssey CLx.

### 3.9 Statistical analysis

Data were analyzed using GraphPad Prism 11 or R (version 4.6.0). When no sex differences were observed, data from both sexes were pooled. All results were considered statistically significant when *p* < 0.05. Bonferroni corrections were applied to significant ANOVAs, and Fisher’s tests were used for significant Chi-square tests.

#### 3.9.1 Evoked behavioral data and Mouse Grimace Scale

Data from von Frey up-down and mouse grimace scale were analyzed using a two-way ANOVA (Fig. 1) or three-way ANOVA (Fig. 2). Paintbrush and needle behavioral data were analyzed using *X^2^* tests.

**Figure 1.**
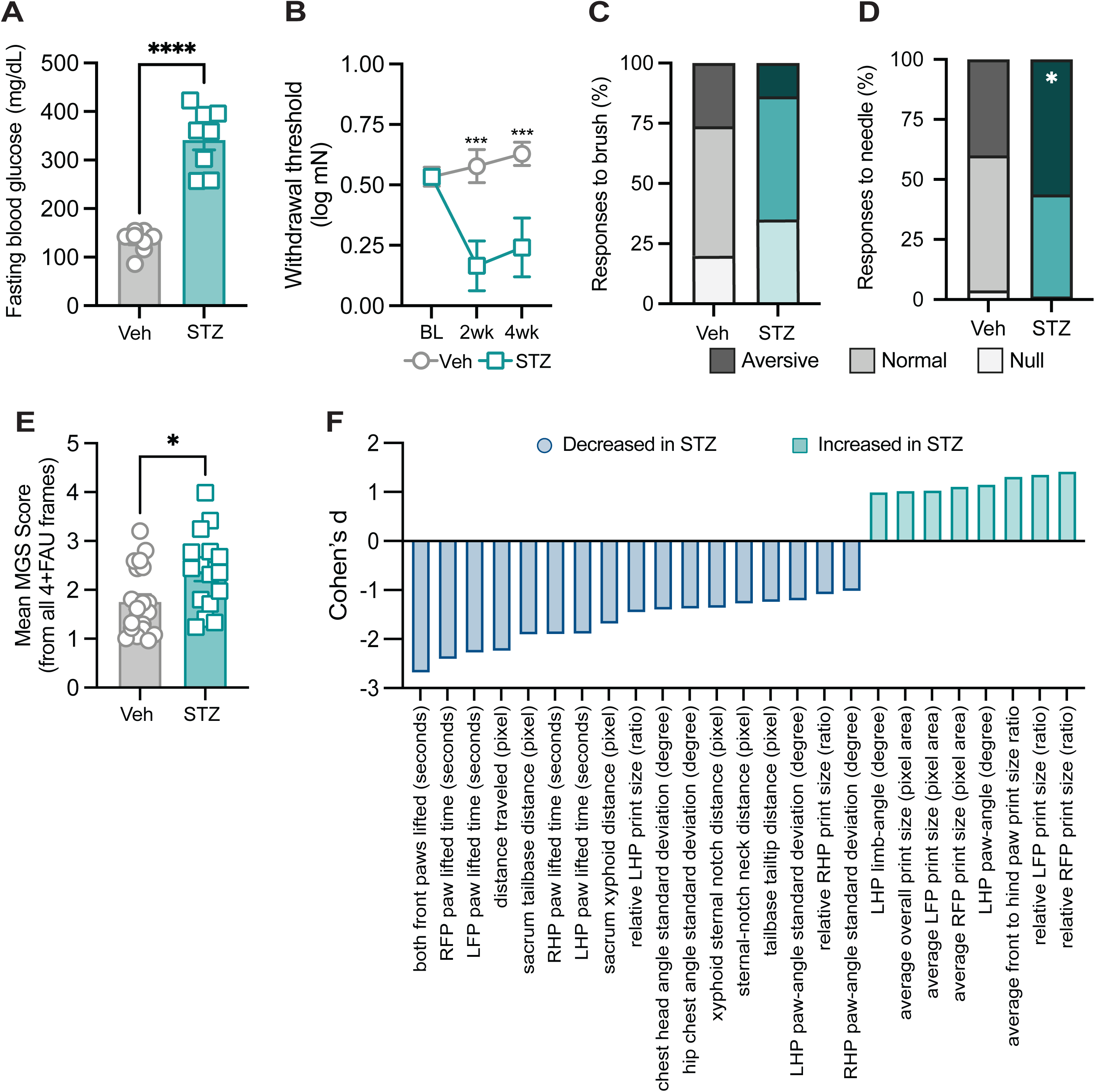
Streptozotocin-injected diabetic mice develop increased mechanical hypersensitivity, increased grimacing, and altered posture. Mice injected with streptozotocin (STZ) develop hyperglycemia (A, measured 1 week post-induction; unpaired t-test, t = 8.746, df=14, *P* <0.0001). STZ diabetic mice show decreased withdrawal thresholds (B; 2-way ANOVA with repeated measures, STZ F_(1,14)_ = 20.17, *p* = 0.0005, interaction of time and STZ F_(2.28)_*, p* = 0.0201, Bonferroni’s multiple comparisons test STZ BL vs 2 weeks *p* = 0.0064, BL vs 4weeks *p* = 0.0360). 4 weeks of induction, STZ diabetic mice do not respond significantly differently from controls when stimulated with a light brush (C; *X*^2^_(2)_ = 6.445, *P* = 0.0398; null responses Fisher’s test *P =* 0.0508; aversive responses Fisher’s test *P =* 0.0742). Diabetic mice also respond more aversively to hind paw needle stimulation than vehicle-injected controls (D, *X^2^ = 6.779, p* = 0.0337; aversive responses Fisher’s test*, p* = 0.0174). Diabetic mice have a higher mean grimace score than controls (F). The standardized mean difference (Cohen’s d) between STZ-injected and vehicle-injected mice was calculated for all BlackBox Bio measures measured from awake, undisturbed behaviors, yielding 26 statistically significant measurements.

**Figure 2.**
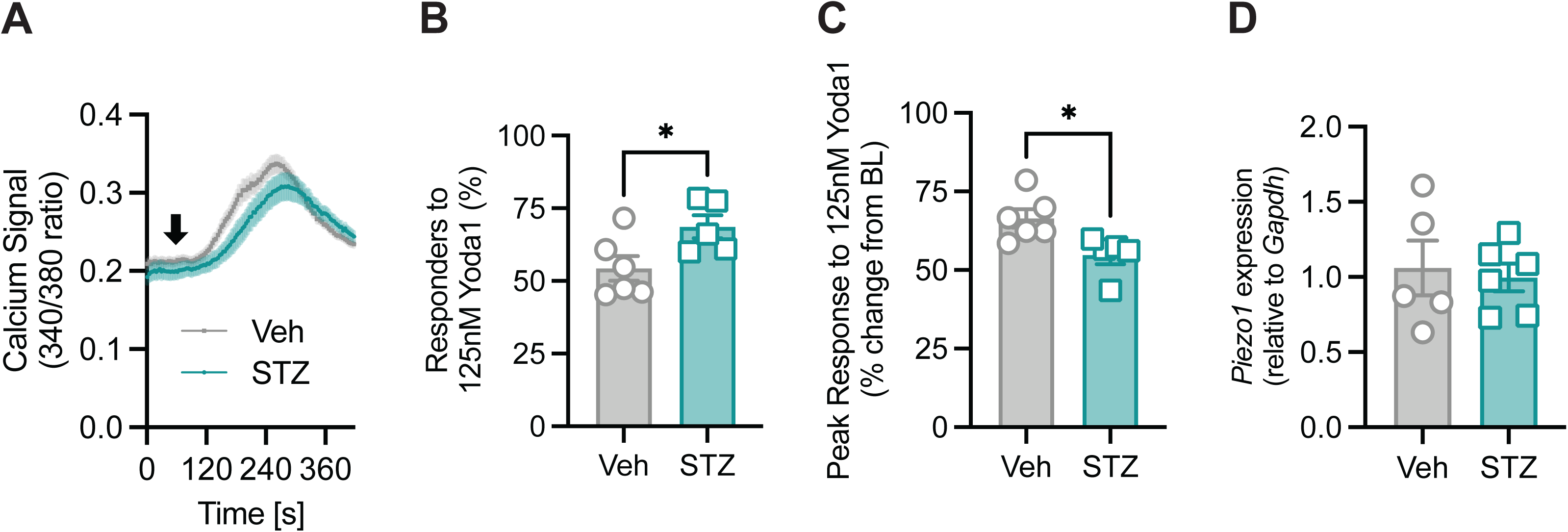
Keratinocytes from Diabetic mice are sensitized to PIEZO1 agonist application. Representative composite trace of Fura-2 AM calcium imaging of keratinocytes exposed to 125 nM Yoda1 (A). More keratinocytes from diabetic mice respond to Yoda1 than controls (B; unpaired t-test, t = 2.426, df = 9, *P* = 0.0382). The peak magnitude of these responses is smaller in responding keratinocytes from Diabetic mice than in control keratinocytes (C, unpaired t-test, t = 2.816, df = 9, *P* = 0.0202). No expression changes are noted in epidermal *Piezo1* mRNA relative to *Gapdh* (D, unpaired t-test, t = 0.3314, df = 9, *P* = 0.7479). Each dot represents a biological replicate, with n = 5-6 per treatment group.

#### 3.9.2 BlackBox Bio data analysis

BlackBox Bio software outputs 90+ features measuring body angles, weight bearing, and pressure. For each feature, the standardized mean difference (Cohen’s d) between STZ-injected and vehicle-injected mice was calculated using a pooled standard deviation estimator. Group comparisons were performed using two-sample Welch’s t-tests to account for potential variance heterogeneity between groups. To control for multiple comparisons across features, we adjusted raw p-values using the Benjamini-Hochberg false discovery rate (FDR) procedure. Features were considered statistically significant at FDR < 0.05 with Cohen’s d >0.05. All analyses were performed in R version 4.6.0.

#### 3.9.3 Calcium imaging and qPCR

Calcium imaging data are plotted per biological replicate, for which 80-100 cells were sampled from across three cover glasses per sample. All calcium imaging data were analyzed using unpaired t-tests. Data from qPCR experiments were analyzed using unpaired t-tests (Fig 2).

#### 3.9.4 Wound healing assays

Wound area was measured using Fiji software and normalized to the wound area after induction. *In vivo* and *in vitro* wound healing data were analyzed using a three-way ANOVA.

## 4 Results

### 4.1 Streptozotocin-diabetic mice develop punctate mechanical hypersensitivity, increased grimacing, hunched body posture, and decreased locomotion

To test whether keratinocyte PIEZO1 contributes to mechanical hypersensitivity, we used the streptozotocin (STZ)-induced T1D model, which develops robust mechanical hypersensitivity and can be paired with genetically modified mouse models. First, we confirmed hyperglycemia in STZ-injected diabetic mice compared to vehicle-injected controls. Diabetic mice had significantly higher blood glucose levels 3 hours after fasting than controls (Fig. 1A). Next, we assessed mechanical hypersensitivity in STZ-injected diabetic mice using von Frey thresholds. Diabetic mice showed decreased paw withdrawal thresholds by 2 weeks after induction compared with vehicle-injected littermates (Fig. 1B). Because patients with DPN exhibit complex sensory presentation, including both hypersensitivity and hyposensitivity to mechanical stimuli, we tested responses to additional mechanical stimuli, including a noxious needle prick and a light dynamic brush stimulation. Four weeks after induction, diabetic and control mice showed no statistically significant differences in their responses to dynamic brush stimulation of the hind paw (Fig. 1C); however, diabetic mice showed increased aversive responses to a needle prick in the hind paw (Fig. 1D). In addition to mechanically evoked sensory dysfunction, patients with DPN also report non-evoked, spontaneous pain[1]. To assess whether non-evoked behaviors are altered in diabetic mice, we analyzed facial grimace of diabetic and nondiabetic mice 4 weeks post-induction. Diabetic mice showed higher grimace scores than their control counterparts (Fig. 1E). To understand how diabetes may affect whole-animal behavioral changes that may be relevant to diabetic pain, we performed automated postural assessment using BlackBox Bio to quantify movement and postural changes in diabetic mice. The standardized mean difference (Cohen’s d) between STZ-injected and vehicle-injected mice was calculated for all BlackBox bio measures (Suppl. Table 1) to identify significantly shifted behavioral features in diabetic mice (Fig. 1F). Diabetic mice spent less time with their front paws lifted and had larger print size. Additionally, diabetic mice traveled a shorter distance and hunched more often, as indicated by decreased angles between the sacrum and tail base, the sacrum and xiphoid process, and the sternal notch and neck (Fig. 1F).

Altogether, these findings demonstrate that STZ diabetic mice exhibit increased punctate mechanical hypersensitivity and increased grimacing. In addition, STZ diabetic mice show marked changes in locomotion and posture, although these non-evoked measures may reflect broader effects of diabetes and cannot be attributed specifically to pain.

### 4.2 Keratinocytes isolated from STZ diabetic mice are more responsive to PIEZO1 activation

Having found that STZ diabetic mice develop mechanical hypersensitivity, we next asked whether diabetes altered PIEZO1 function in keratinocytes. We examined PIEZO1 responsiveness in keratinocytes isolated from STZ diabetic and control mice using a subthreshold concentration of the PIEZO1 agonist Yoda1. We found that a higher proportion of diabetic mouse keratinocytes responded to Yoda1 bath application (Fig. 2B). The average calcium response in STZ diabetic keratinocytes was smaller than in controls (Fig. 2C). Next, we asked whether PIEZO1 expression differs between STZ diabetic and control mouse keratinocytes. Real-time quantitative PCR revealed similar *Piezo1* mRNA expression between STZ diabetic and nondiabetic hind paw epidermis (Fig. 2D). Altogether, these data suggest that diabetic keratinocytes are more responsive to PIEZO1 agonist Yoda1 independent of *Piezo1* mRNA upregulation.

### 4.3 Epidermal PIEZO1 deletion specifically attenuates diabetic mechanical hypersensitivity

Keratinocyte PIEZO1 is necessary for normal mechanical sensation and actively contributes to paclitaxel-induced peripheral neuropathy[28,29]; however, the contribution of keratinocyte PIEZO1 in diabetic mechanical hypersensitivity remains unexplored. Epidermal PIEZO1 conditional knockout mice (PZ1cKO) and littermate controls (Wt) were injected with STZ or vehicle and assessed for mechanical sensitivity. STZ diabetic Wt mice showed a robust decrease in paw withdrawal threshold compared to non-diabetic Wt mice. In contrast, PZ1cKO mice showed attenuated mechanical hypersensitivity following STZ injection (Fig. 3A). Next, we assessed responses to noxious mechanical stimulation using the needle assay. Wt STZ diabetic mice showed more aversive responses to needle stimulation than Wt vehicle mice. In contrast, PIEZO1 deletion reduced aversive responses in STZ diabetic mice compared with Wt STZ mice (Fig. 3B). We next asked whether epidermal PIEZO1 deletion altered non-evoked behaviors in diabetic mice. STZ diabetic mice showed higher grimace scores than vehicle controls. Epidermal deletion of PIEZO1 did not reduce this effect, as STZ diabetic PZ1cKO mice exhibited similarly elevated grimace scores to those of Wt diabetic mice (Fig. 3C). We next used BlackBox bio analysis to determine whether epidermal deletion of PIEZO1 altered broader locomotor and postural changes associated with STZ-induced diabetes. STZ diabetic mice, regardless of genotype, showed decreased paw lifting and body angles and increased print size compared with vehicle-injected mice (Fig. 3D, E). Together, these findings indicate that epidermal PIEZO1 deletion selectively attenuates mechanically evoked hypersensitivity in STZ diabetic mice, increasing paw withdrawal thresholds and reducing aversive responses to needle stimulation, without altering STZ diabetes-associated increases in grimacing, posture or locomotion.

**Figure 3.**
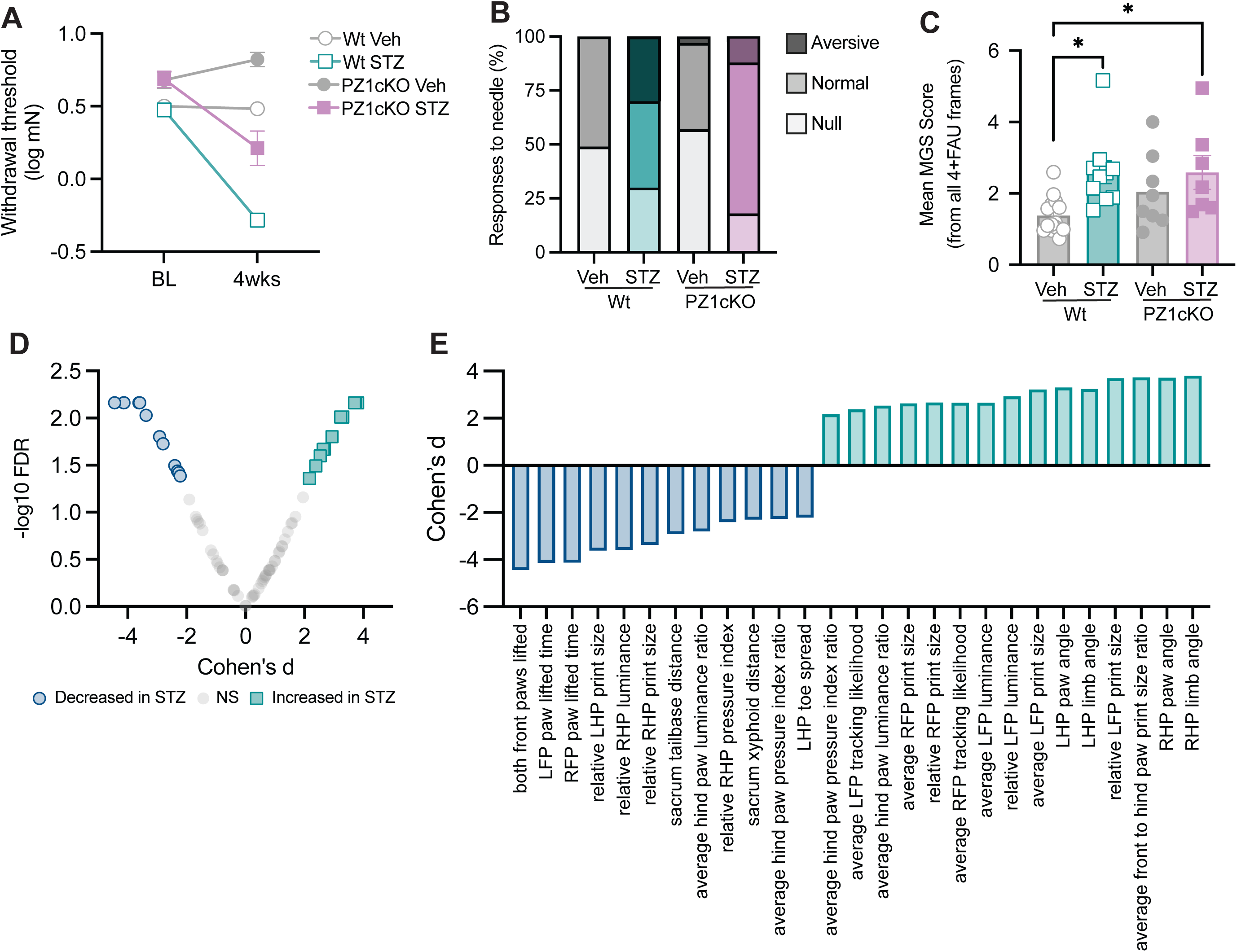
Keratinocyte PIEZO1 contributes to diabetic mechanical hypersensitivity. Diabetic mice develop decreased withdrawal thresholds, which are partially rescued in epidermal conditional knockout of PIEZO1 (PZ1cKO) mice (A; 3-way ANOVA, effect of time F _(1, 72)_ = 17.61, *p*< 0.0001, effect of genotype F_(1,72)_ = 8.450, *p* = 0.0046, main effect of STZ F1.72) 12.83, p = 0.0006, interaction of time and STZ F_(1,72)_ = 25.24, p < 0.0001). Diabetic mice show more aversive responses than vehicle-injected controls, and epidermal deletion of PIEZO1 decreased aversive responses (B; X^2^_(6)_ = 12.64, p = 0.0491). Diabetic mice develop increased mouse grimace score 4 weeks post-induction that is not rescued by epidermal deletion of PIEZO1 (C, 2-way ANOVA, significant main effect of STZ F_(1,28)_ = 5.815, *P* = 0.0227). Assessment of postural and locomotor features in Ctrl and PIEZO1cKO mice shows no genotype effect, but a significant difference in 25 features attributable to STZ-induced effects (D, E).

### 4.4 Epidermal PIEZO1 deletion did not alter *in vivo* diabetic wound healing

In addition to sensory dysfunction, patients with diabetes also develop poor wound healing that increases risk for amputation[27]. Given previous evidence that keratinocyte PIEZO1 contributes to wound healing [18], we next asked whether PIEZO1 activity in keratinocytes contributes to impaired wound healing in diabetes. We first assessed keratinocyte-mediated wound closure *in vitro*. Keratinocytes isolated from STZ diabetic mice showed reduced wound closure, though it did not reach statistical significance (p = 0.09; Fig. 4A). This trend mirrors previous literature showing that diabetic keratinocytes are less efficient at wound healing[24,32]. PIEZO1 activation with Yoda1 significantly reduced wound closure in keratinocytes from both STZ diabetic and control mice (Fig. 4A). Next, we tested whether epidermal PIEZO1 deletion altered diabetic wound healing *in vivo.* PZ1cKO and Wt mice injected with STZ or vehicle received a 4 mm diameter full-thickness dorsal skin wound. STZ diabetes induction modestly impaired wound closure; however, epidermal PIEZO1 deletion did not improve wound healing (Fig. 4B). Thus, although PIEZO1 activation inhibits keratinocyte wound closure *in vitro*, epidermal PIEZO1 deletion does not rescue impaired wound healing following STZ diabetes induction.

**Figure 4.**
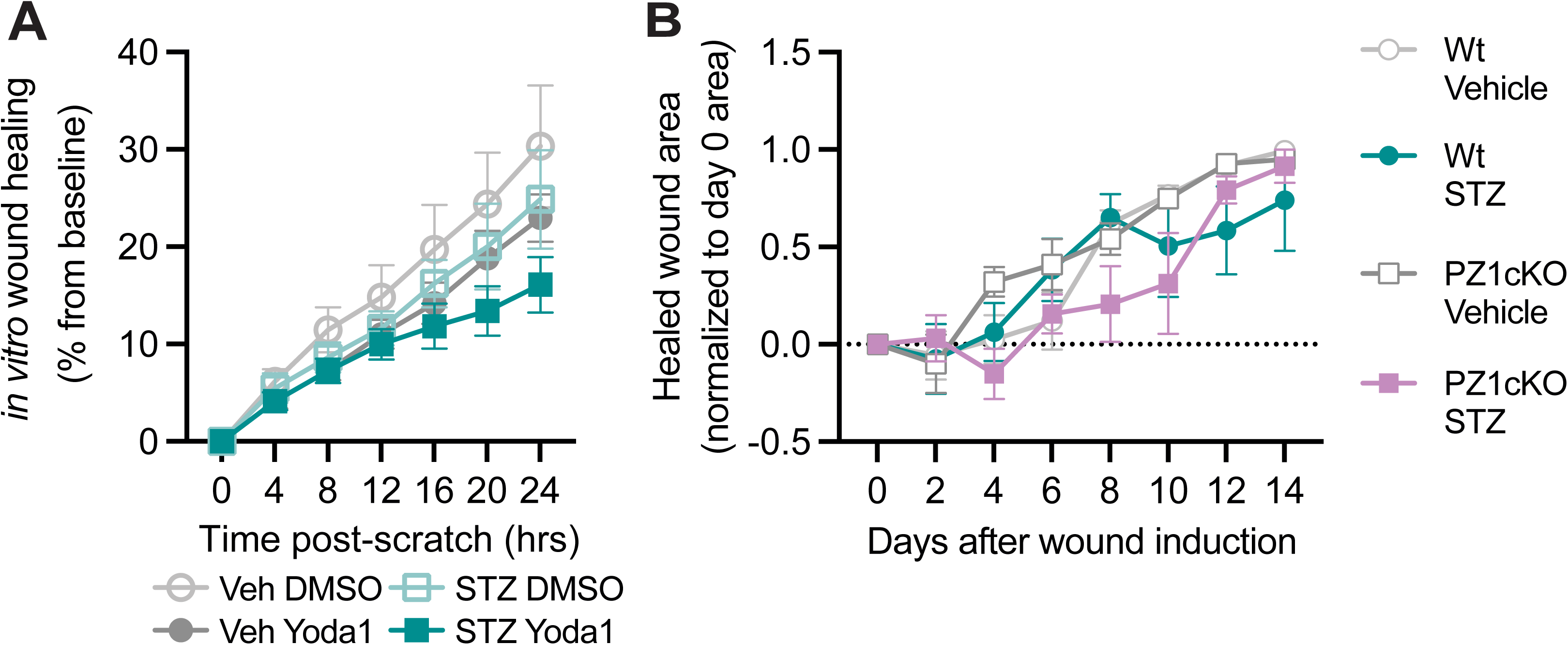
PIEZO1 deletion does not rescue wound healing deficits in diabetic mice. Yoda1 application impairs *in vivo* keratinocyte wound closure (A; 3-way ANOVA with repeated measures; time F _(6, 90)_ = 91.26, *P <* 0.0001; diabetes F _(1,15)_ = 3.199, *P* = 0.0939; yoda1 F _(1,15)_ = 5.668, *P* = 0.0310; time x diabetes F _(6,90)_ = 2.674, *P =* 0.0196; time x yoda1 F _(6,90)_ = 3.657, *P =* 0.0027; n = 4-5 mice per group). Deletion of PIEZO1 from keratinocytes had no effect on STZ diabetic nor control mice following induction of a 4mm dorsal skin wound (B; 3-way ANOVA with repeated measures; time F _(6,102)_ = 38.68, *P* < 0.0001; genotype F _(1,17)_ = 0.0847, *P* = 0.7745; diabetes F _(1,17)_ = 3.167, *P* = 0.0930; time x genotype F _(6,102)_ = 0.7756, *P* = 0.5909; time x diabetes F _(6,102)_ = 0.301, *P* = 0.9351; genotype x diabetes F _(1,17)_ 0.2286, *P* = 0.6386; time x genotype x diabetes F _(6, 102)_ = 1.654, *P* = 0.140).

Unexpectedly, STZ diabetic male PIEZO1cKO mice died as early as 2 weeks after induction (Suppl. Fig. 1A), while females survived the entire experimental timeframe (Suppl. Fig. 1B). We examined whether epidermal PIEZO1 status aggravated hyperglycemia in diabetic male mice. Following a 3-hour fast, male STZ diabetic PZ1cKO mice had elevated blood glucose compared to male STZ diabetic Wt mice (Suppl. Fig. 1C); however, the blood glucose levels are comparable to those previously reported in the literature, which are only associated with ∼20% mortality following >10days post-STZ injection[12]. Next, we examined whether this increased mortality was driven by off-target PIEZO1 deletion. We used the mTmG mouse line, which allows detection of Cre drivers throughout the body via presence of Green Fluorescent Protein (GFP). As expected, GFP was detected within the skin of mice that express our Cre driver; however, no expression was detected within the dorsal root ganglia (DRG), kidney, or lung (Suppl Fig. 1E).

### 4.5 Keratinocytes isolated from Type 2 diabetic mice are more responsive to PIEZO1 activation

Next, we asked whether increased keratinocyte PIEZO1 was exclusive to the STZ diabetic mouse model or extended beyond the STZ model of T1D to a T2D mouse model. Using calcium imaging, we measured responses to Yoda1 in keratinocytes isolated from *db/db* and control hind paw skin. Similar to our findings in the STZ-injected mice, a greater proportion of keratinocytes from *db/db* mice responded to Yoda1 compared with controls (Fig. 5B). In contrast to STZ model keratinocytes, Yoda1-responsive keratinocytes from *db/db* mice also showed greater magnitude responses than controls (Fig. 5C). Thus, we observed increased proportion of Yoda1-responsive keratinocytes in two distinct mouse models of diabetes, although response magnitudes differ across models.

**Figure 5.**
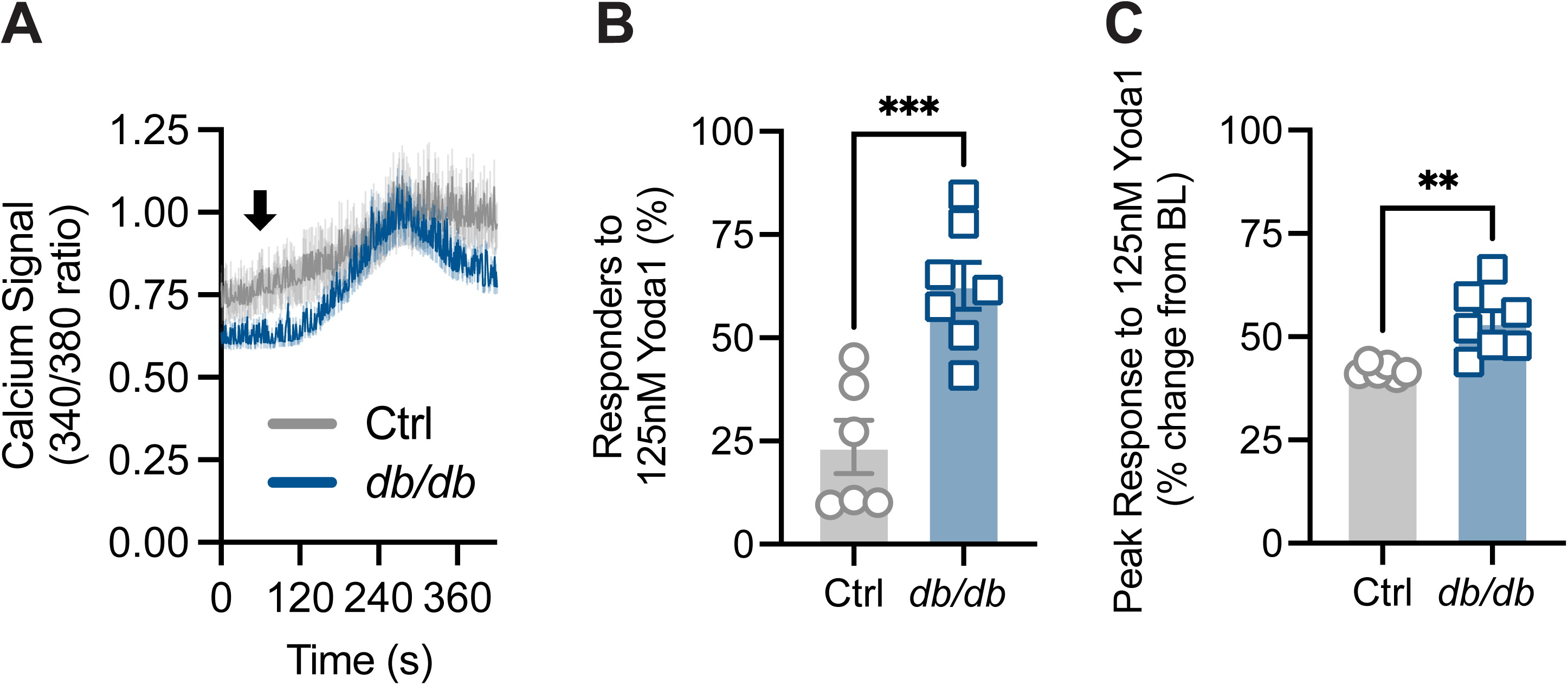
Keratinocytes from *db/db mice* are more responsive to a PIEZO1 agonist. Representative composite trace from Control and *db/db* mouse keratinocytes exposed to 125nM Yoda1 (A). More keratinocytes from *db/db* mice respond to 125nM Yoda1 compared to controls (B, unpaired t-test t = 3.740, df = 15, *P* = 0.0020). *db/db* keratinocytes showed larger peak-magnitude responses than controls (C, unpaired t-test t, df = 15, *P* = 0.0026).

### 4.6 Assessment of PIEZO1 responsiveness in keratinocytes isolated from diabetic human donor skin

Having shown that keratinocytes from diabetic mice are more responsive to a PIEZO1 agonist, we next asked whether keratinocytes from human donors with T2D also showed increased PIEZO1 responsiveness. We assessed Yoda1 responsiveness in keratinocytes isolated from skin from human donors with T2D and non-diabetic controls. Unlike our rodent model findings, keratinocytes isolated from T2D patient skin responded similarly to keratinocytes from non-diabetic skin donors (Fig. 6B). Additionally, keratinocytes from patients with T2D responded at comparable magnitudes to those from non-diabetic controls (Fig. 6C). Samples assayed here include various locations—including breast, cheek, hand, and wrist (Table 1). These sites differ significantly from where DPN manifests (hands and feet) and the site from which rodent keratinocytes are collected. Accordingly, we obtained 6-mm post-mortem ankle skin punches from organ donors to assess PIEZO1 responsiveness in keratinocytes isolated from donors with diabetes (T2D) or no history of diabetes. Keratinocytes isolated from ankle skin from individuals with T2D and controls show no difference in the proportion of Yoda1 responders and response magnitudes (Fig. 6D-F). These data highlight the need to further investigate heterogeneity in PIEZO1 responses in epidermal keratinocytes from diabetic individuals.

**Figure 6.**
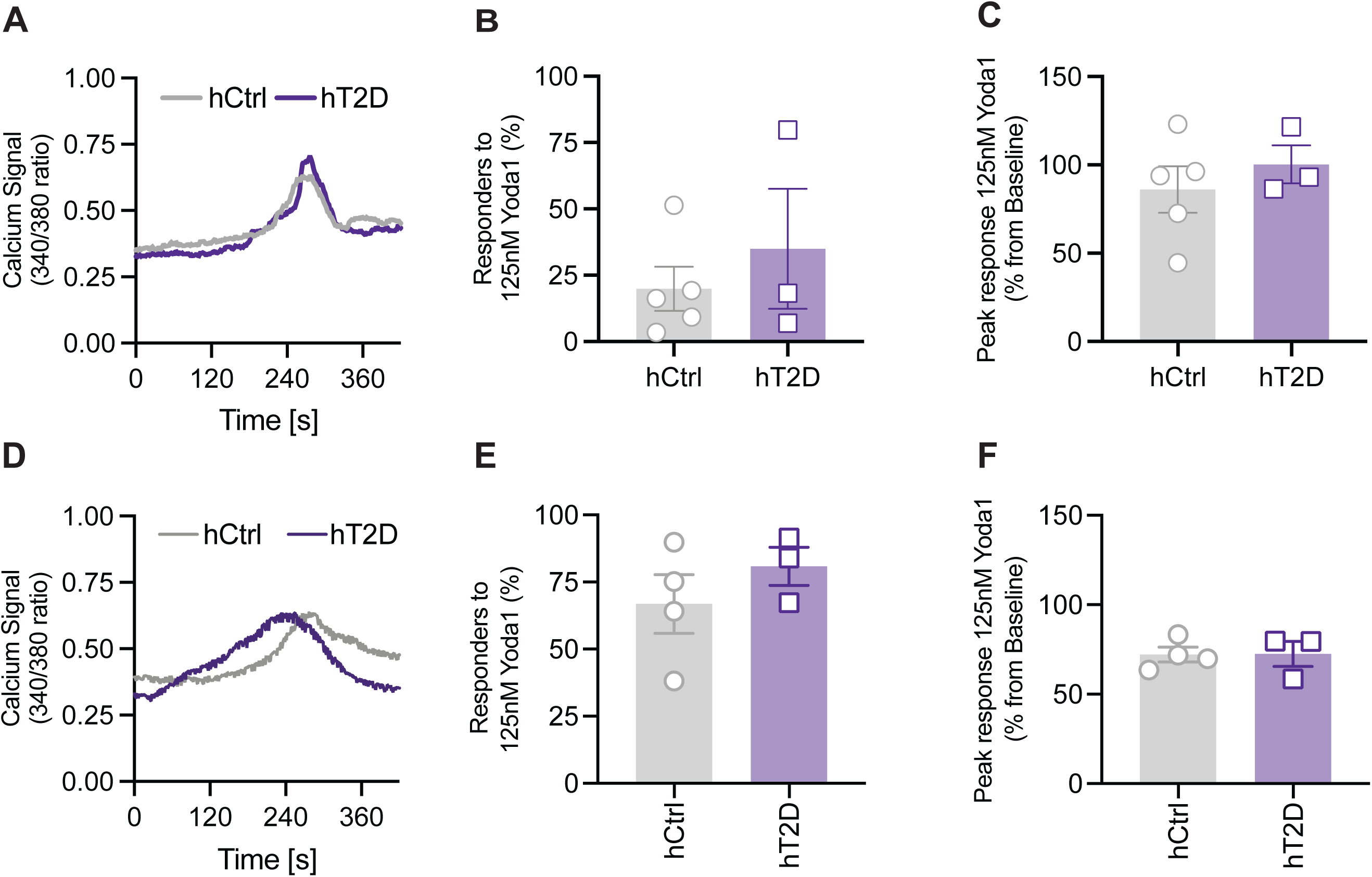
Keratinocytes from human donors with T2D show Yoda1 responses comparable to non-diabetic controls. Representative traces from human keratinocytes exposed to 125 nM Yoda1 (A). Keratinocytes from healthy controls and donors with T2D showed similar population percentages (B; unpaired t-test t = 0.7579, df = 6) and peak response magnitudes (C; unpaired t-test t = 0.7455, df = 5, *P* = 0.4895). Representative traces from human keratinocytes exposed to 125nM Yoda1 (D). Characterization of PIEZO1-responsive population (E; unpaired t-test t = 0.9876, df = 5, *P* = 0.3687) and response magnitude (F; unpaired t-test, t = 0.05119, df = 5, *P* = 0.9612) in keratinocytes from *post-mortem* ankle skin from donors with a history of T2D and controls.

**Table 1.**
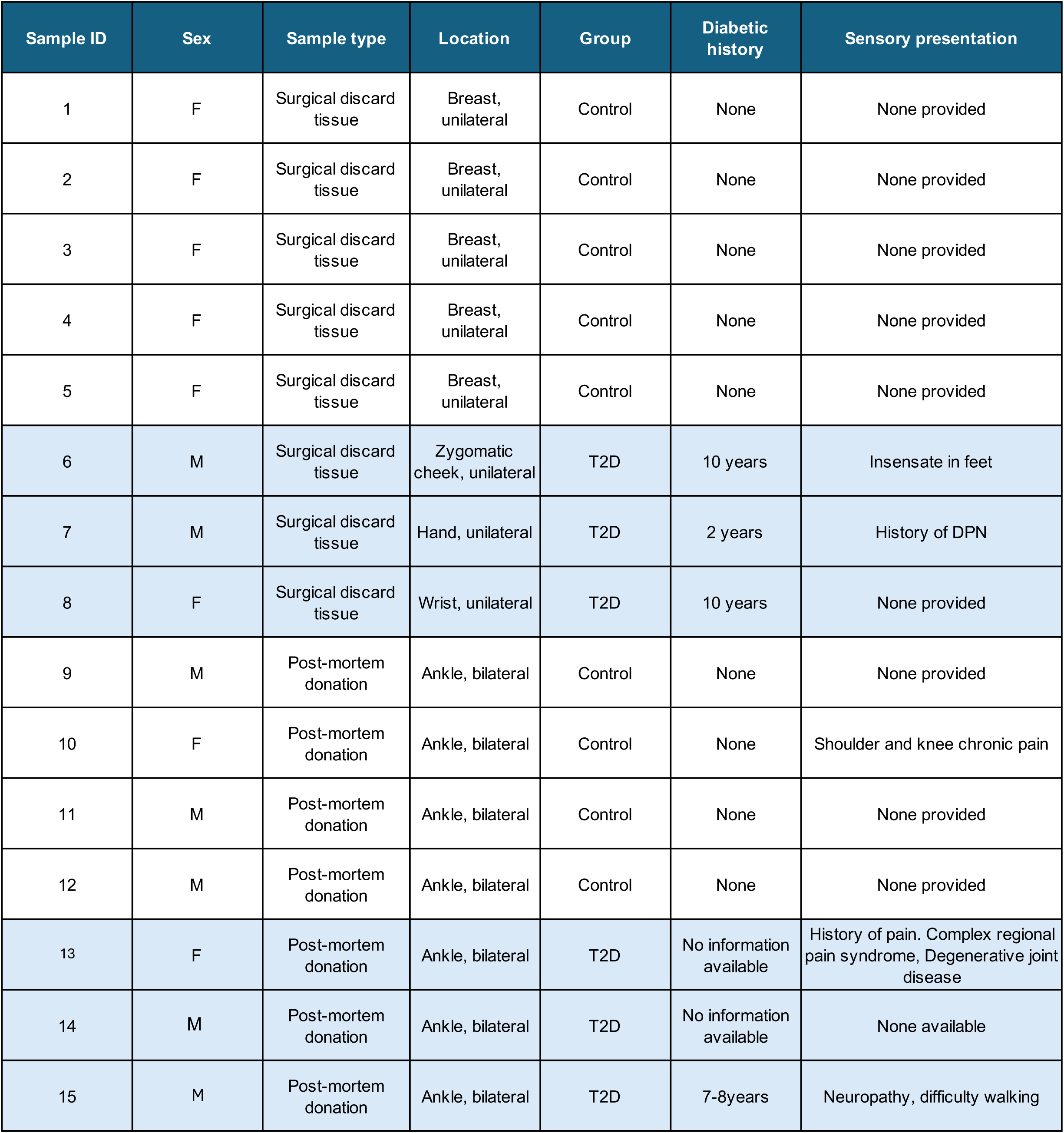
Information on skin samples from human donors. De-identified skin donor information used for human keratinocyte culture and calcium imaging experiments.

| **Sample ID** | **Sex** | **Sample type** | **Location** | **Group** | **Diabetic history** | **Sensory presentation** |
|---|---|---|---|---|---|---|
| 1 | F | Surgical discard tissue | Breast, unilateral | Control | None | None provided |
| 2 | F | Surgical discard tissue | Breast, unilateral | Control | None | None provided |
| 3 | F | Surgical discard tissue | Breast, unilateral | Control | None | None provided |
| 4 | F | Surgical discard tissue | Breast, unilateral | Control | None | None provided |
| 5 | F | Surgical discard tissue | Breast, unilateral | Control | None | None provided |
| 6 | M | Surgical discard tissue | Zygomatic cheek, unilateral | T2D | 10 years | Insensate in feet |
| 7 | M | Surgical discard tissue | Hand, unilateral | T2D | 2 years | History of DPN |
| 8 | F | Surgical discard tissue | Wrist, unilateral | T2D | 10 years | None provided |
| 9 | M | Post-mortem donation | Ankle, bilateral | Control | None | None provided |
| 10 | F | Post-mortem donation | Ankle, bilateral | Control | None | Shoulder and knee chronic pain |
| 11 | M | Post-mortem donation | Ankle, bilateral | Control | None | None provided |
| 12 | M | Post-mortem donation | Ankle, bilateral | Control | None | None provided |
| 13 | F | Post-mortem donation | Ankle, bilateral | T2D | No information available | History of pain. Complex regional pain syndrome, Degenerative joint disease |
| 14 | M | Post-mortem donation | Ankle, bilateral | T2D | No information available | None available |
| 15 | M | Post-mortem donation | Ankle, bilateral | T2D | 7-8years | Neuropathy, difficulty walking |

## Discussion

Our findings identify epidermal PIEZO1 as a contributor to mechanically evoked hypersensitivity in diabetic mice. Conditional deletion of epidermal PIEZO1 increased von Frey withdrawal thresholds and aversive responses to needle stimulation but did not alter diabetes-associated grimacing, postural or locomotor features. Keratinocytes isolated from rodent models of T1D and T2D exhibited a greater proportion of Yoda1-responsive cells, despite unchanged epidermal *Piezo1* mRNA in the STZ diabetic model. In contrast, human donor keratinocytes did not show a consistent diabetes-associated increase in Yoda1 responsiveness. Together, these findings implicate epidermal PIEZO1 in diabetic sensory dysfunction while highlighting the need to expand on downstream mechanisms and their relevance and potential translatability to human treatment.

### Behavioral characterization of the STZ diabetic mouse model

Individuals with DPN present with a complex sensory phenotype, including spontaneous pain, allodynia, and progressive sensory loss[14]. Although the STZ mouse model of diabetes reliably develops mechanical hypersensitivity as measured by von Frey up-down testing, responses to other mechanical modalities have not been extensively characterized. We show that following 4 weeks of uncontrolled diabetes, STZ-injected mice develop mechanical hypersensitivity to hind paw needle stimulation. Increased mechanical hypersensitivity to von Frey and needle stimulation is consistent with phenotypes of painful DPN in patients[1]. Although seemingly paradoxical, patients with DPN also develop mechanical hyposensitivity, particularly to light touch. Consistent with this phenotype, we observed more null responses to dynamic brush stimulation in our diabetic mice, though *post hoc* analysis did not reach statistical significance. We believe this may be an early indication that STZ diabetic mice may develop progressive sensory loss, mirroring the complex phenotype in individuals with DPN. This study focuses primarily on early timepoints of diabetes. As sensory loss is progressive in individuals with DPN, future studies should examine how responses to multiple mechanical stimulus modalities change between early and late stages of DPN.

### Keratinocytes contribute to diabetic mechanical hypersensitivity through PIEZO1 signaling

Recent work has shown that non-neuronal cells, such as keratinocytes, actively contribute to thermal and mechanical sensation[5,29,30,40]. PIEZO1 is highly expressed in mouse skin[11], particularly in keratinocytes where it is required for normal mechanical sensation[29]. Although increased PIEZO1 activity has been linked to mechanical hypersensitivity in a model of chemotherapy-induced peripheral neuropathy[28], prior to this study, it was unknown whether keratinocyte PIEZO1 contributes to mechanical hypersensitivity in metabolic disorders associated with sensory dysfunction, such as diabetes. We show that epidermal PIEZO1 knockout attenuates mechanical hypersensitivity to application of a von Frey filament and a needle in a diabetic mouse model (Fig. 3 A, B). Epidermal PIEZO1 deletion did not alter grimacing, locomotion, or postural measurements. This behavioral specificity is consistent with a role of keratinocyte PIEZO1 in mechanically evoked sensation, whereas grimacing, posture, and locomotion are governed by higher-order structures for which keratinocyte signaling contribution has not been described.

One open question is why diabetic keratinocytes exhibit heightened responses to the PIEZO1 activator Yoda1. One principal mechanism for heightened PIEZO1 activity is through the regulation of membrane fluidity. Cholesterol, oxysterols, fatty acids, and sphingomyelins within the cell membrane modulate PIEZO1 activity[16,34,38,42]. As dyslipidemia is rampant in diabetes, it is possible it may contribute to sensitization of PIEZO1 [15,17,20,26,41,48]. By modulating membrane raft formation, dyslipidemia may also increase the activity of pattern-recognition receptors, such as Toll-like receptors (TLRs) [4,22,36]. Keratinocytes are essential to barrier immunity and, as such, express many pattern-recognition receptors, such as TLR4 and the receptor for advanced glycation end-products (RAGE)[23,31]. In DPN, TLR4 and RAGE are activated by advanced glycation end-products and high mobility group box [2,6,7]. Activation of these receptors in turn activates protein kinase A and protein kinase C, which directly regulate PIEZO1 activity[51]. Whether TLR4/RAGE pathways intersect with PIEZO1 in DPN remains an exciting, unexplored prospect.

Mechanical stimulation of keratinocytes results in ATP release[30], a major signaling pathway through which keratinocytes modulate normal mechanical sensation. As PIEZO1 sets the mechanical threshold for mechanically activated inward currents in keratinocytes[29], increased PIEZO1 responsiveness of diabetic keratinocytes may result in increased ATP release onto sensory axons. Keratinocytes also form synapse-like interactions with sensory axons [44]. In skin samples from human donors with small fiber neuropathy, increased keratinocyte-sensory afferent synaptic-like contacts have been described [36]; however, whether these synaptic-like contacts change in DPN and whether their presence relates to painful DPN presentation remains unexplored. Future studies should dissect how diabetes disrupts keratinocyte-sensory neuron communication, either through juxtacrine or paracrine signaling, and how this shifts mechanical sensation as disease progresses.

### Unexpected findings in PIEZO1cKO mice

Keratinocyte PIEZO1 plays a key role in wound healing by coordinating mechanosensation and cell migration. Holt et al. showed that a gain-of-function mutation reduces keratinocyte migration and wound healing. PIEZO1 also influences metabolic pathways related to proliferation, with deletion decreasing glycolysis markers like *Aldoa* and *Glut1*. Epidermal PIEZO1 knockout did not significantly improve *in vivo* wound healing in STZ diabetic mice, in contrast with previously published work [6]; however, these differences may reflect methodological variations. Three main differences between previous work include the wound induction method, the timing after STZ administration, and the STZ dose and timing for diabetes induction. While we used a 4 mm full-thickness skin punch, Ma *et* al. used subcutaneously implanted magnets to trigger wounds via mechanical stress. Another divergence is diabetes induction and timing of wound healing studies related to the method of diabetes induction: we induced with a total of up to 240 mg/kg across 10 days and performed wound healing studies 5-6 weeks following induction, while Ma *et al.* used 100 mg/kg STZ injection 3 days in a row and performed wound healing experiments within the first 2 weeks following induction. The timing of wound-healing studies following diabetes induction is particularly important, as cellular mechanisms may shift as diabetes pathology progresses. Sensory neurons release mediators, particularly peptides such as Calcitonin Gene-Related Peptide, Substance P, and Vasoactive Intestinal Peptide, that tune wound healing (as reviewed in [49]). As such, by 6 weeks post-induction, retraction of sensory afferents may significantly shift the epidermal environment such that keratinocyte PIEZO1 deletion does not fully rescue wound healing in diabetes.

An unexpected finding from these experiments was the marked mortality among male STZ diabetic PIEZO1cKO mice. Although fasting blood glucose was significantly higher in these mice than in STZ diabetic Wt counterparts (Suppl. Fig. 3D), mice with similar hyperglycemic levels are reported to survive up to 21 weeks after STZ-induced diabetes [7], with only ∼20% mortality previously reported. We found no evidence of off-target K14-Cre activity in the DRG, kidney, or lung, although off-target K14-Cre activity may only be revealed after diabetes induction. Another possibility is that disrupting epidermal PIEZO1 signaling may impair glucose internalization within the epidermis, thereby aggravating disease pathology. Recent work shows that epidermal PIEZO1 deletion decreases keratinocyte *Glut1* mRNA, an insulin-independent glucose transporter[50]. In addition, recent work suggests that keratinocyte PIEZO1 activation may promote glucose internalization[24]. Further research is needed to determine how PIEZO1 modulates glucose uptake across organs and between sexes, but keratinocyte involvement in insulin-independent glucose handling might explain the higher fasting blood glucose in our diabetic PIEZO1cKO mice.

## Conclusion

Our work identifies epidermal PIEZO1 as a contributor to mechanically evoked hypersensitivity in diabetic mice, but provides no evidence that epidermal PIEZO1 deletion improves diabetic wound healing. This distinction between sensory and wound-healing outcomes suggests that epidermal PIEZO1 does not regulate these processes in the same way. Identifying diabetes-associated alterations in keratinocyte responsiveness and their effects on keratinocyte-to-sensory afferent signaling may reveal approaches beyond PIEZO1. This would allow for increased selectivity in treating painful diabetic neuropathy.

## Acknowledgements

The authors thank the skin donors and their families for their generous donation. The authors thank Anvitha Sriram, Vivien Blecking, and Anthony Menzel for their technical assistance and maintenance of mouse lines used throughout the manuscript. We are grateful to the funding sources that supported this research: 5R01NS070711-17 to CLS, 1R01CA308976-01A1 to CLS, and 5F32NS138223-03 to JDE. This project was supported by the MCW Engineering Core team at the Medical College of Wisconsin by the NIH shared equipment grant 1S10OD032136-01 *3D Printer*.

## Supplementary materials

## Supplementary materials

Suppl. Table 1. Features measured by BlackBox Bio. List of outputs provided by BlackBox Bio analyses.

Suppl. Fig 1. Keratinocyte PIEZO1 deletion results in increased mortality in male, but not female, mice following STZ injection. Regardless of diabetes or genotype, female mice survive through the course of the experiments (A); however, Diabetic male PIEZO1cKO mice have increased mortality as early as 2 weeks post-induction (B). 1 week post-induction, diabetic female mice do not show genotype-specific differences in fasting blood glucose (C; 2-way ANOVA, STZ F (1,18) = 114.4, *P < 0.0001*, Genotype F (1,18) = 4.604, *P =* 0.0458, Interaction F (1,18) = 0.0987, *P = 0.7569*) while male diabetic PIEZO1cKO mice have significantly higher fasting blood glucose compared to control diabetic mice (D; 2-way ANOVA, STZ F (1,20) = 65.59, *P* < 0.0001, Genotype F (1,20) = 5.148, *P* = 0.0345, Interaction F (1,20) = 5.427, *P = 0.0304*). Keratin 14-specific GFP expression in dorsal root ganglia, footpad, kidney, and lung tissues.

