## Supplementary figures and images for "Keratinocyte PIEZO1 contributes to diabetic mechanical hypersensitivity"

### Supplemental Figure 1

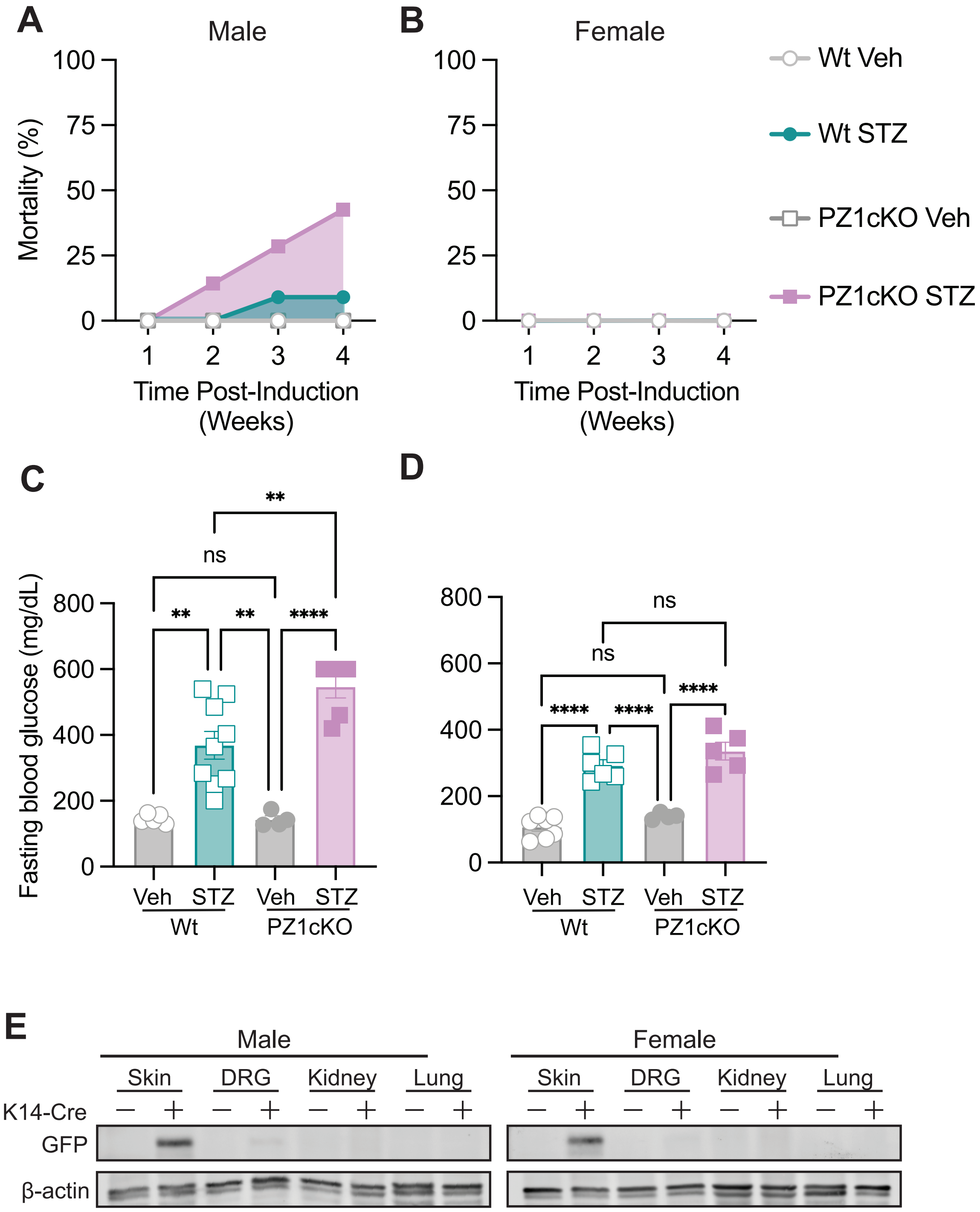

A
Male
Mortality (%)
100
75
50
25
0
1
2
3
4
Time Post-Induction (Weeks)
B
Female
100
75
50
25
0
1
2
3
4
Time Post-Induction (Weeks)
Wt Veh
Wt STZ
PZ1cKO Veh
PZ1cKO STZ
C
Fasting blood glucose (mg/dL)
800
600
400
200
0
**
ns
**
**
****
Veh
STZ
Veh
STZ
Wt
PZ1cKO
D
800
600
400
200
0
ns
ns
****
****
****
Veh
STZ
Veh
STZ
Wt
PZ1cKO
E
Male
Skin
DRG
Kidney
Lung
Female
Skin
DRG
Kidney
Lung
K14-Cre
— + — + — + — +
— + — + — + — +
GFP
β-actin
